# Effect of pectin removal in two species with contrasting resistance to embolism spread

**DOI:** 10.64898/2026.11.26.769578

**Authors:** Zhe He, Fulton E. Rockwell, Cristina Ferrer-Blanco, Juan M. Losada, N. Michele Holbrook

## Abstract

- The ability of pit membranes to suppress embolism spread varies dramatically across species, but the physical basis of this variation remains poorly understood.
- We obtained vulnerability curves of stem segments from *Betula nigra* (vulnerable) and *Ostrya virginiana* (resistant), pretreated with a calcium-chelating solution to remove calcium crosslinks or pectolyase to remove pectin, then perfused solutions with or without Triton X-100 surfactant. We used transmission electron microscopy (TEM) to image pit membranes with and without pectin.
- Pectin removal increased P_50_ by 51% in *Betula* and 41% in *Ostrya*, preserving interspecific differences. Calcium removal did not affect *Betula* but increased P_50_ in *Ostrya* by approximately 1 MPa. In both species, surfactant measurements and TEM-derived pit membrane thickness support the idea that pectin removal allows cellulose fibrils to slide and rearrange, altering the local material compliance and effective pore size for embolism spread.
- These results highlight pectin chemistry as a significant component of plant embolism resistance, but not the only factor responsible for interspecific variation in P_50_. Other potential contributors include the number of cellulose layers, cellulose microfibril density, and the presence of compounds such as lignin that may also interact with cellulose.

Air-seeding, Cavitation, Cellulose, Embolism, Pit membranes, Pectin.

## Introduction

The spread of embolism within the xylem reduces hydraulic conductance, ultimately leading to desiccation and mortality of vascular plants (Wheeler et al. 2005; Choat et al. 2008; Mantova et al. 2022). Embolism spread is caused by increasing xylem tensions during drought, leading to the penetration of an air-water interface through a pit membrane, a process known as air-seeding (Tyree and Sperry 1989; Zimmermann 1981). The metric P_50_, defined as the pressure at which 50% of xylem hydraulic transport capacity has been lost (Tyree and Zimmermann 2002), can be extracted from vulnerability curves that plot percent loss of xylem conductance against xylem tension. Woody angiosperms possess P_50_ values that range from -10 MPa to -1 MPa (Choat et al. 2012; Hacke et al. 2000; Pockman and Sperry 2000; Bouche et al. 2016), with P_50_ positively correlated with increasing rainfall as well as with climate variables that account for both the variation in potential evapotranspiration and seasonality of precipitation (Choat et al. 2012). There is also notable variation observed within-species, across different sites, or at various times of the year (Pockman and Sperry 2000; Charrier et al. 2018; Sorek et al. 2021; Kolb and Sperry 2373). For instance, desert species in upland sites are more resistant to embolism spread than riparian species, and this is true also for individuals within the same species: the mean cavitation pressures among *Prosopis velutina* individuals located at upland and riparian sites differed by ∼ 3 MPa (Pockman and Sperry 2000). *Vitis vinifera* was reported to increase their overall embolism resistance throughout growing seasons by around 0.7 MPa (Sorek et al., 2020; Charrier et al., 2018). These observations highlight a fundamental question: What underlies the variation in P_50_ between species and across different environments?

Intervessel pit membranes are critical structures for preventing embolism spread (Sorek et al. 2021; Lens et al. 2022), but the physical basis for the observed differences in P_50_ between species is not fully resolved. Pit membrane thickness is the parameter most consistently correlated with embolism resistance in angiosperms (Lens et al. 2011; Hacke et al. 2017; Lemaire et al. 2021; Levionnois et al. 2021; Lens et al. 2022; Isasa et al. 2023). However, it does not appear to be known to what extent the density of cellulose microfibrils and non-cellulosic components, the volumetric water content, or some other explanatory factor accounts for differences in pit membrane thickness.

Pectin, a branched polysaccharide in plant primary cell walls, has been reported as a significant contributor to a plant’s ability to resist air-seeding (Dusotoit-Coucaud et al. 2014; Fanton and Brodersen 2021; He et al. 2026). Enzymatic digestion of pectin dramatically increases P_50_ (i.e., makes it less negative) in *Fagus sylvatica*, *Populus tremula* (Dusotoit-Coucaud et al. 2014), several grape species (Fanton and Brodersen 2021), and *Acer rubrum* (He et al. 2026). The increase in P_50_ in multiple species suggests that pectin, despite having a low shear modulus (Salima et al. 2022), plays a mechanical role in resisting the spread of embolism. Removal of calcium crosslinks from pectin has been shown to increase xylem vulnerability to embolism (less negative P_50_), with the magnitude of the effect varying among species (Sperry & Tyree, 1988; Herbette & Cochard, 2010). Previous work on *Acer rubrum* combined pectin digestion with the perfusion of surfactant solutions to probe the mechanical properties of pit membranes with and without pectin (He et al. 2026). These results suggest that pectin stabilizes the cellulose network against lateral displacement by air intrusion within the pit membrane. When pectin is absent, the pit membrane becomes exceptionally compliant, allowing the growth of holes to a size that allows air-seeding to occur.

Here we investigate whether pectin is responsible for interspecific differences in P_50_, such that the complete disruption of pectin compromises the resistance to embolism spread to the same level across species. To test this hypothesis, we examined two woody species: *Ostrya virginiana*, known for its robust embolism resistance, and *Betula nigra*, a more vulnerable species, using the same methods as in a recent study of *Acer rubrum*, a species with an intermediate P_50_ (Choat et al. 2012). The overarching goal of our comparative approach is to provide insight into the physicochemical basis of xylem hydraulic safety and adaptative strategies for drought.

## Materials and Methods

### Plant material

We selected *Betula nigra* and *Ostrya virginiana* for our study based on their known resistance to air-seeding and relatively short maximum vessel length, a characteristic that helps avoid artifacts in vulnerability curves generated by the centrifuge technique (Torres-Ruiz *et al.,* 2017).

Branches of *Betula nigra* were collected from two trees (∼3-4 m tall and ∼15 cm DBH) growing on the Harvard University campus. The selected trees were from a group planted in a single row, allowing access to unshaded branches. For *Ostrya virginiana*, branches were harvested from two trees growing at the Arnold Arboretum of Harvard University (Plant ID: 586-2008*A; 1373-83*A).

Sampling took place during summer and early autumn of 2024. Prior to 11 am (or anytime on a rainy day), branches > 80 cm in length were collected by cutting in air. The cut end was immediately immersed in water and successively trimmed at least ten times in 2 cm segments to release the tension in the xylem. The stems had a final length of 28 cm long for both species, with leaves removed and exposed xylem area (0-3 sites per branch) sealed with Loctite 409 Instant Adhesive and Loctite SF 7452 accelerator. The ends of stems were debarked, wrapped with parafilm, and attached to 0.125-inch ID/0.250-inch OD silicone tubing (Helix Medical, USA) filled with water. Maximum vessel lengths were measured via the air injection method described in Zimmermann and Jeje 1981. The average maximum lengths were 18 cm +/- 3 cm (mean +/- se) for *B. nigra* (n=6), and 19 +/- 5 cm for *O. virginiana* (n=6).

### Experimental design

We measured vulnerability curves on stem segments (28 cm) allocated at random between three chemical treatments: control, pectin removal, and calcium removal. The control and pectin removal segments were measured either with or without surfactant in the flushing and measurement solutions, as were the calcium removal stems of *O. virginiana*. Calcium removal stems of *B. nigra* were not measured with surfactant, as calcium removal was not expected to induce a change in P_50_ for that species (Herbette and Cochard, 2010). Each treatment group had n=6 replication, such that the total number of stems used for vulnerability curves was 30 for each species. The control stems were flushed with a standard solution (20 mM KCL; Torres-Ruiz et al. 2012) at 0.2 MPa acropetally for at least 5 min. For groups with surfactant, the flushing and measurement solution consisted of 20 mM KCl with 0.1% w/v Triton X-100, following a similar protocol described in Choat et al., 2004. Because the concentration of Triton X-100 (0.154 mM) is below its critical micelle concentration (∼0.224 mM; Dharaiya and Bahadur, 2012), perfusing surfactant solutions through our stems is not expected to affect the mechanical properties of the pectin fraction within pit membranes (Joshi et al. 2016). Each solution was filtered using a 0.2 µm syringe filter (Pall Medical, UK) prior to perfusion.

### Pectin and calcium removal treatments

We used a chelating solution (10 mM NaPO_4_, pH=10) to perform the calcium removal treatments. Stem segments were perfused with the chelating solution under a pressure of 0.2 MPa for 1 hour, following the protocol described in Herbette and Cochard 2010. During perfusion, 0.2 µm syringe filters were used to reduce the likelihood of particles entering the stem that could clog the xylem. Each end of the stem segment was perfused for 30 min with the NaPO_4_ solution, followed by flushing with 20 mM KCl for 2.5 minutes from each end.

In the pectin removal treatment, a 0.1% (v/w) pectolyase solution was prepared in a 5 mM MES (2-(N-morpholino)ethanesulfonic acid) buffer at pH=5 and filtered using a 0.2 µm syringe filter. A minimum of 3 mL of the pectolyase solution was then perfused through the stems from the proximal end under a driving pressure of 0.2 MPa for ∼15 minutes. Afterwards, the perfused stems were incubated at 37°C for 2 hours, following the methods described by Dusotoit-Couchaud et al. in 2010. Following the incubation period, 1-2 mm discs were carefully removed from both ends of the stems using a razor blade to refresh the ends (He et al. 2026).

Subsequently, the stems were flushed with the standard solution in the no-surfactant group (n=6) or the surfactant solution (n=6) in the surfactant group.

### Xylem Vulnerability Curves

Vulnerability curves were constructed using the centrifugal force method with a rotor that could accommodate stems of 28 cm in length (Alder et al. 1997). Prior to spinning the stems, we measured each sample’s maximum conductance, *K_max_*. Subsequently, the stems were subject to increasingly greater tension (−0.25 or -0.5 MPa step increments) by spinning them in a centrifuge (Sorval RC-5C, Thermo Scientific) for 5 min with the conductance being measured after each spin. The conductance was recorded once the balance readings stabilized after (∼1 min), and the measurements were completed no longer than 5 min after each spin.

We utilized a two-balance setup to measure hydraulic conductance to account and correct for radial flows within stems (capacitive storage) as described in He et al (2026). The percent loss of conductance (PLC) at each tension was calculated as:

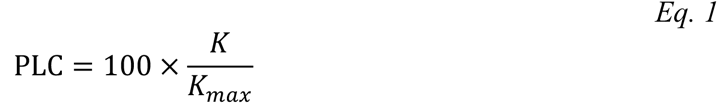

where *K* is calculated conductance, which is the difference in mass flow rates under two driving pressures divided by the difference between the driving pressures (He et al., 2026).

For each vulnerability curve, a Weibull function was fitted (Ogle et al., 2009):

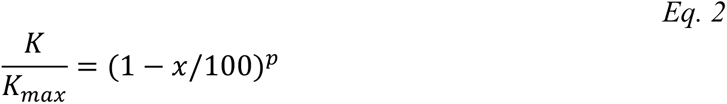

Where *p* = 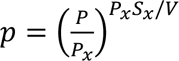 and 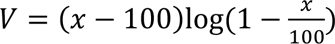 . The xylem pressure (P) where x% of the conductivity is lost is *P_x_*, thus, *P*_50_ represents the pressure causing a 50% loss in hydraulic conductance. *S_x_* is the derivative at x (% MPa^-1^).

The relationship between effective pore size and pressure difference across the membrane can be found by comparing the P_50_ values of stems with and without surfactant. Thus, we calculated the effective Laplace radius *R_eff_*:

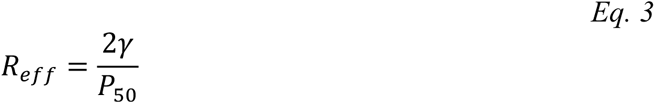

where *γ* is the surface tension of the perfused liquid.

To calculate the proportional change in P_50_ due to chemical treatments, we normalized the change by the corresponding P_50_ values of control groups:

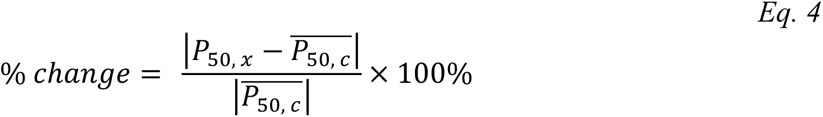

where *P*_50,_ *_x_* represents the P_50_ value of either calcium removal or pectin removal group, and *P*_50,_ *_c_* is the P_50_ value of the control group.

### Transmission Electron Microscopy Imaging

For each treatment condition (before and after pectolyase treatment), three 5 cm stem segments from *Betula nigra*, *Acer rubrum*, and *Ostrya virginiana* were retained for transmission electron microscopy (TEM). Each segment was cut into 1 cm pieces, which were dehydrated sequentially in 20%, 40%, 60%, 80%, and 100% ethanol for 20 min at each concentration, followed by a second wash in 100% ethanol, and stored at room temperature before further processing.

Following a modified protocol from Jansen et al. (2009), samples were then rehydrated through a descending ethanol series (100%, 90%, 70%, 50%, and 30%; 2 h per step) in 0.05 M phosphate-buffered saline (PBS). Xylem tissue was cut into 2 mm^3^ cubes with a scalpel and washed three times in PBS (2 h per wash). Samples were post-fixed in osmium tetroxide for 4 h, dehydrated through an ascending ethanol series (30%, 50%, 70%, 90%, and 100%; 2 h per step), and incubated three times in 100% ethanol (2 h each). The tissue was subsequently infiltrated with LR White resin (London Resin Company, Reading, UK) using increasing resin-to-ethanol concentrations (30%, 50%, 70%, and 100% resin; 12 h per step), followed by three 12 h changes in 100% LR White. Samples were placed in molds filled with fresh LR White and polymerized under UV light at 4 °C for 6 h.

The resulting blocks were trimmed, and ultrathin sections (80nm) were cut using a Leica EM UC7 ultramicrotome (Leica Microsystems, Wetzlar, Germany) and mounted on 200-mesh Formvar-coated copper grids. Sections were examined with a JEOL JEM-1400 transmission electron microscope (JEOL, Tokyo, Japan) operated at 80 kV, and images were acquired with a Gatan ES1000W high-resolution CCD camera (Gatan Inc., Pleasanton, CA, USA). Image analysis was performed using ImageJ (NIH, Bethesda, MD, USA). For each species and treatment, ten pits were measured for pit membrane thickness, pit chamber depth (maximum distance between the membrane and the pit chamber wall), and pit membrane diameter.

### Statistical Tests

For testing the impact of chemical treatments and surfactants on P_50_ and Laplace radii, which included incomplete treatment combinations, differences among treatment groups were analyzed using one-way ANOVA with treatment as a fixed factor (**Table S1-2**). Effects of surfactant treatment and chemical treatment were evaluated using two-way ANOVA with interaction terms included (**Table S3-6**).

Estimated marginal means (EMMs) were calculated from fitted models using the *emmeans* package in R. Pairwise comparisons were performed using Tukey-adjusted contrasts to control the family-wise error rate (α = 0.05). Compact letter displays were used to indicate significant differences among groups in figures; groups sharing the same letter were not significantly different.

For comparing the effect of pectin removal on P_50_ across species, species (*Betula nigra*, *Acer rubrum*, and *Ostrya virginiana*) and chemical treatment (control vs. pectin removal) were used as fixed factors. Differences in proportional change in P_50_ among species (**Table S7**) were evaluated using one-way ANOVA, followed by pairwise comparisons with adjusted *P*-values. Groupings are reported at both α = 0.05 and α = 0.01 to illustrate the robustness of differences among species. Normality of pit dimension measurements was verified using the Shapiro-Wilk test. Differences between treatment means were evaluated using Welch’s *t*-test, with statistical significance defined at *P* < 0.05.

All values are presented as estimated marginal means ± standard error (SE), with 95% confidence intervals unless otherwise stated. All statistical analyses were conducted in R (version 2026.01.1+403; R Core Team).

## Results

### Effects of chemical treatments

Pectin removal from the pit membranes of *Betula nigra* and *Ostrya virginiana* dramatically affected their vulnerability curves (**Fig. 1**). For *B. nigra*, P_50_ shifted from -1.7 +/- 0.1 MPa (mean +/- sd) to -1.0 +/- 0.1 MPa after pectin removal, representing a 41% increase in P_50_ relative to the control (*P* < 0.05). For *O. virginiana*, the values shifted from -3.7 +/- 0.1 MPa to 1.8 +/- 0.2 MPa following pectin removal, a 51% increase in P_50_ (*P* < 0.05).

**Figure 1.**
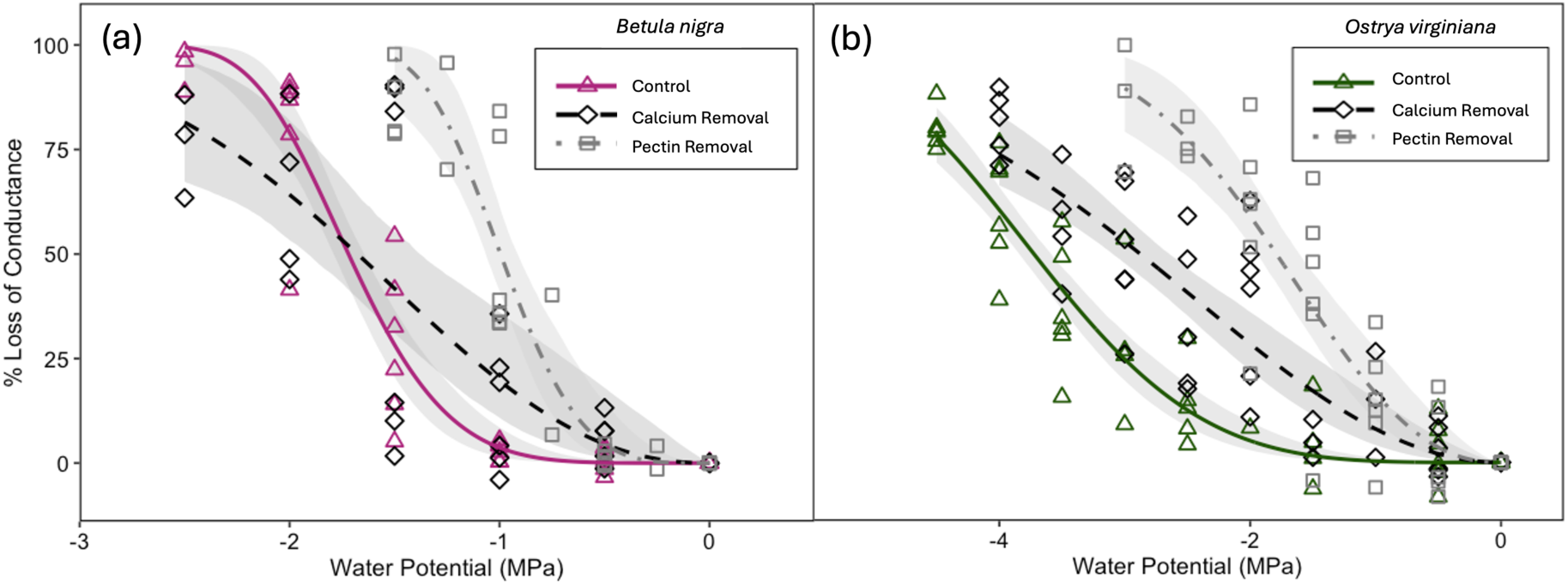
Vulnerability curves for control, calcium removal, and pectin removal treatments in *Betula nigra* (A) and *Ostrya virginiana* (B). Curves were fitted using the Weibull function. Shaded gray regions indicate 95% confidence intervals. Symbols represent individual measurements (n = 6 per treatment), with line and symbol types defined in the legend for each treatment.

Calcium removal did not alter the resistance to embolism spread for *B. nigra*; the P_50_ value for the calcium removal group was -1.7 +/- 0.1 MPa, identical to the control *(P* > 0.05). In contrast, the P_50_ value *O. virginiana* shifted from -3.7 +/- 0.1 MPa to -2.9 +/- 0.3 MPa after calcium removal, a proportional change of 22% *(P* < 0.05). Removal of pectin and calcium increased the radial flow between the xylem and the surrounding parenchyma cells in both species (**Fig. 1**).

### Effects of surfactant

Perfusing stems in the control treatment with surfactant solutions (0.1% v/w Triton X-100) increased P_50_ in both species (**Fig. 2**, **Fig. 3a,c**). For *B. nigra*, the P_50_ value shifted from -1.7 +/- 0.1 MPa to -1.1 +/- 0.1 MPa (*P* < 0.05), and for *O. virginiana*, the P_50_ value shifted from -3.7 +/- 0.1 MPa to -1.4 +/- 0.2 MPa in the control group (*P* < 0.05). In contrast, surfactant did not significantly affect P_50_ values for pectin removal stems in both species, with -1.0 +/- 0.1 MPa without surfactant vs -0.77 +/- 0.1 MPa with surfactant (*P* > 0.05) for *B. nigra* (**Fig. 2a,b**), and - 1.8 +/- 0.2 MPa vs -1.3 +/- 0.1 MPa (*P* > 0.05) for *O. virginiana* (**Fig. 2c,d**).

**Figure 2.**
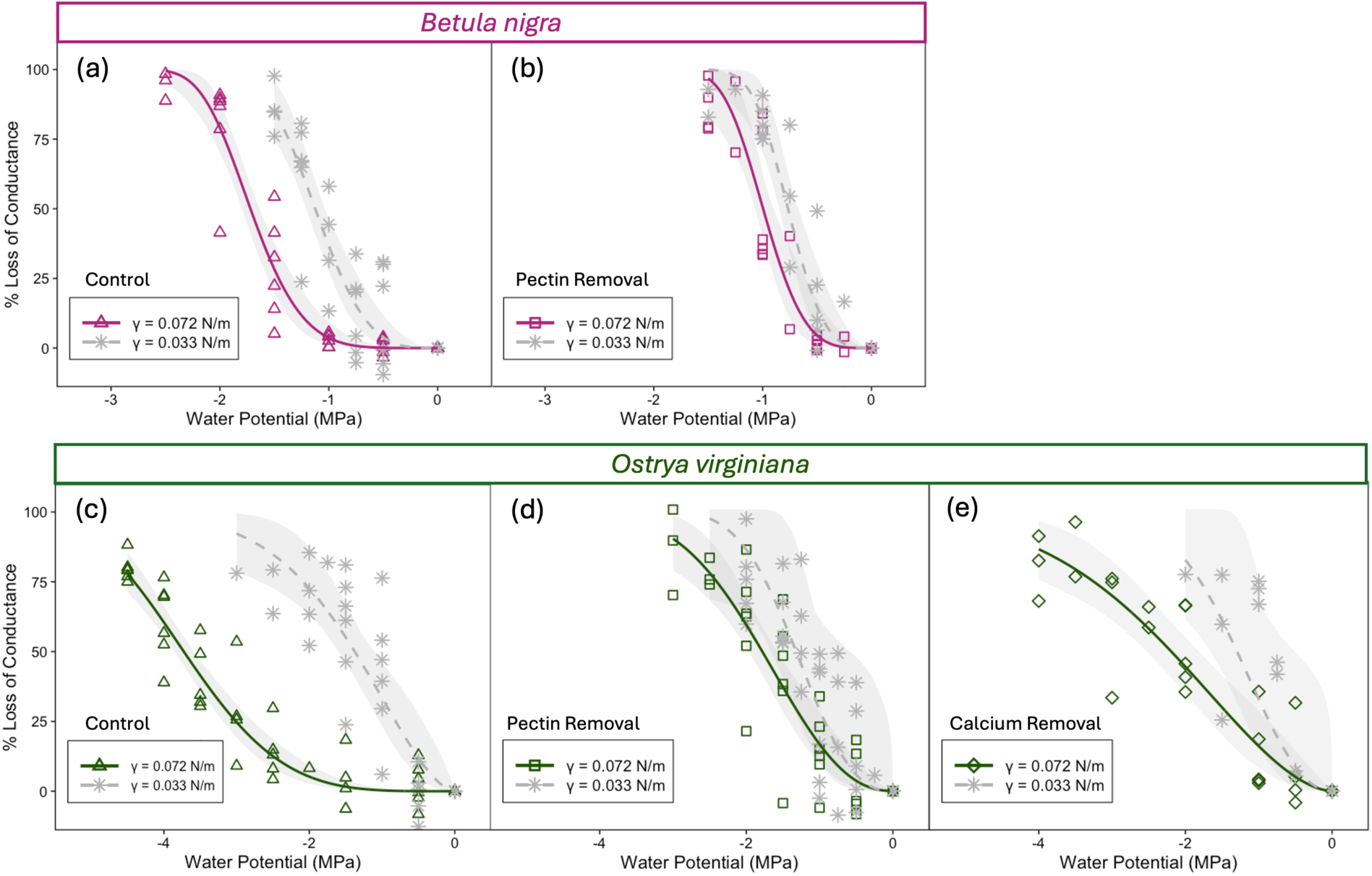
Effects of surfactant treatment. Perfusing surfactant solutions (γ = 0.033 N m⁻¹) shifted vulnerability curves of control (a, c), pectin removal (b, d), and calcium removal (e) treatments in *Betula nigra* (a, b) and *Ostrya virginiana* (c-e). Control samples were perfused with standard solution (γ = 0.072 N m⁻¹). Curves were fitted using the Weibull function, and shaded gray regions indicate 95% confidence intervals. Symbols represent individual measurements (n = 5-6 per treatment), with line and symbol types defined in the legend for each treatment.

**Figure 3.**
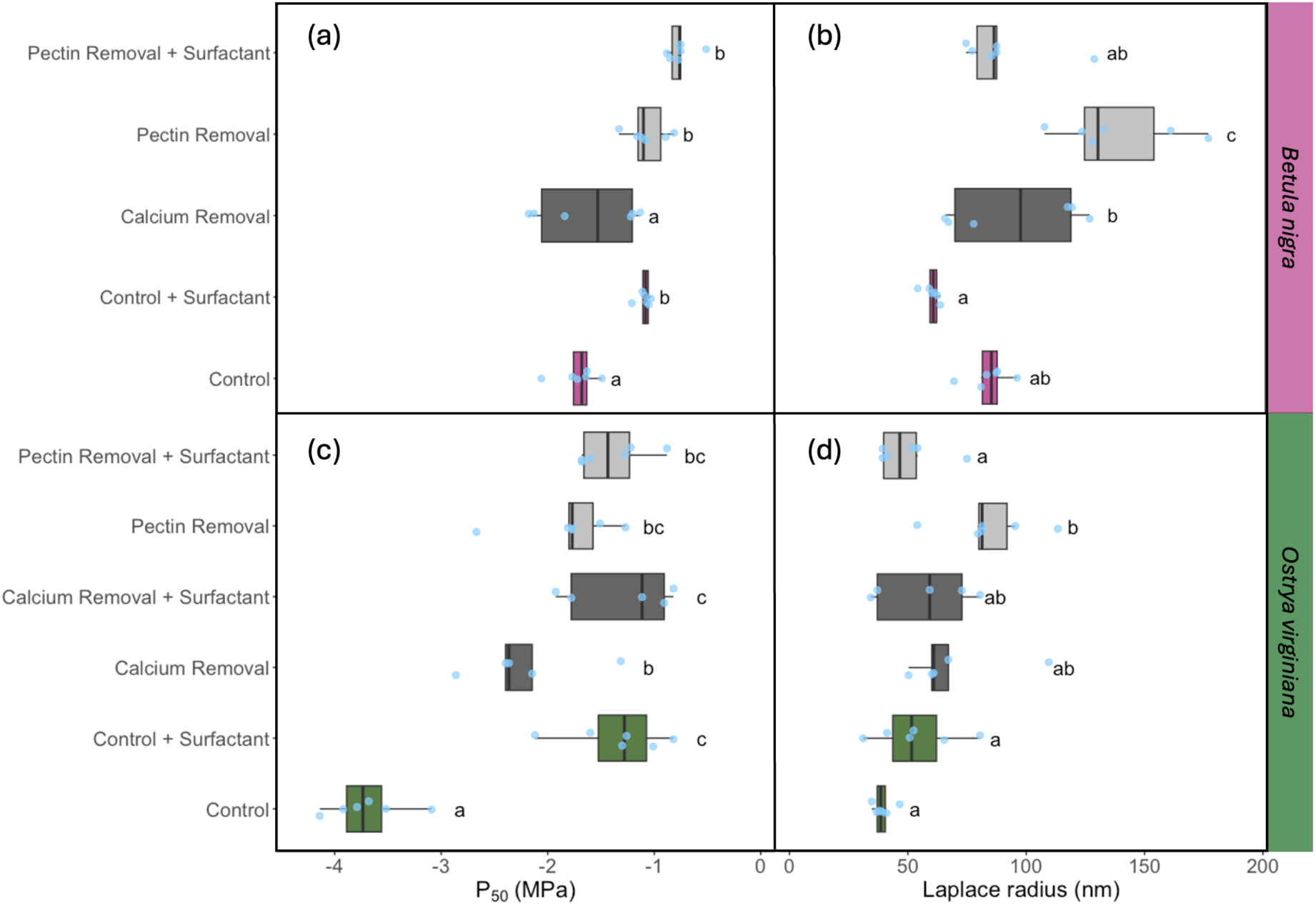
Impact of chemical treatments and surfactants on P_50_ and Laplace radii. Effects of chemical treatments (calcium removal and pectin removal) and surfactant application on P_50_ in *Betula nigra* (a) and *Ostrya virginiana* (b), and on effective Laplace radii calculated from P_50_ values in *Betula nigra* (v) and *Ostrya virginiana* (d). Bars represent means ± SE (n = 5-6 per treatment combination). Different lowercase letters indicate significant differences among treatment groups based on Tukey-adjusted pairwise comparisons (α = 0.05); treatments sharing a letter are not significantly different.

The differences in surface tension between the standard (20 mM KCl) and surfactant (0.1% w/v Triton X-100) solutions can be combined with the measured P_50_ values to estimate an effective Laplace radius (*Eq. 2.3*). In both species, there was no significant difference in effective Laplace radii of control stems measured with and without surfactant (*P* < 0.05), despite air-seeding occurring at different pressures when measured with the two solutions. This is consistent with a material whose pore size is independent of pressure.

In contrast, in stems from which pectin had been removed, the addition of surfactant resulted in a significant difference in the effective Laplace radii in both species. In *B*. *nigra*, pectin removal measured with surfactant decreased the effective Laplace pore size roughly by half (86 +/- 11 nm) compared to the pectin removal stems measured without surfactant (145 +/- 15 nm). In *O. virginiana*, the Laplace radius shifted from 81 +/- 9 nm to 41 +/- 5 nm after adding surfactants. These results are consistent with pectin removal resulting in high ductility around the pores under load.

### TEM images and pit dimensions

Pit membranes of *B. nigra, A. rubrum*, and *O. virginiana* differed in thickness and their responses to pectin removal (**Fig. 4a**). Before pectin removal, pit membranes were thinnest in *B. nigra* (218 ± 37 nm), statistically not different from those of *A. rubrum* (Welch’s test; 240 ± 23 nm; *t* = 1.589, df = 15.26, *P* = 0.133), and thickest in *O. virginiana* (471 ± 28 nm; Welch’s test; t = 17.116, df = 16.52, P = 6.11 × 10⁻¹²). Pectin removal reduced pit membrane thickness by 39% in *A. rubrum* and 66% in *O. virginiana*, the intermediate and resistant species, respectively (**Table 1**). In *B. nigra*, pit membrane thickness after pectin removal was 202 ± 34 nm and did not differ significantly from the control (t = -1.015, df = 17.86, *P* = 0.323; **Table 1**). These values fall within the range of previously reported relationships between pit membrane thickness and *P*_50_ (Supporting Information **Fig. S1**; Li *et al*., 2016), including after pectin removal.

**Figure 4.**
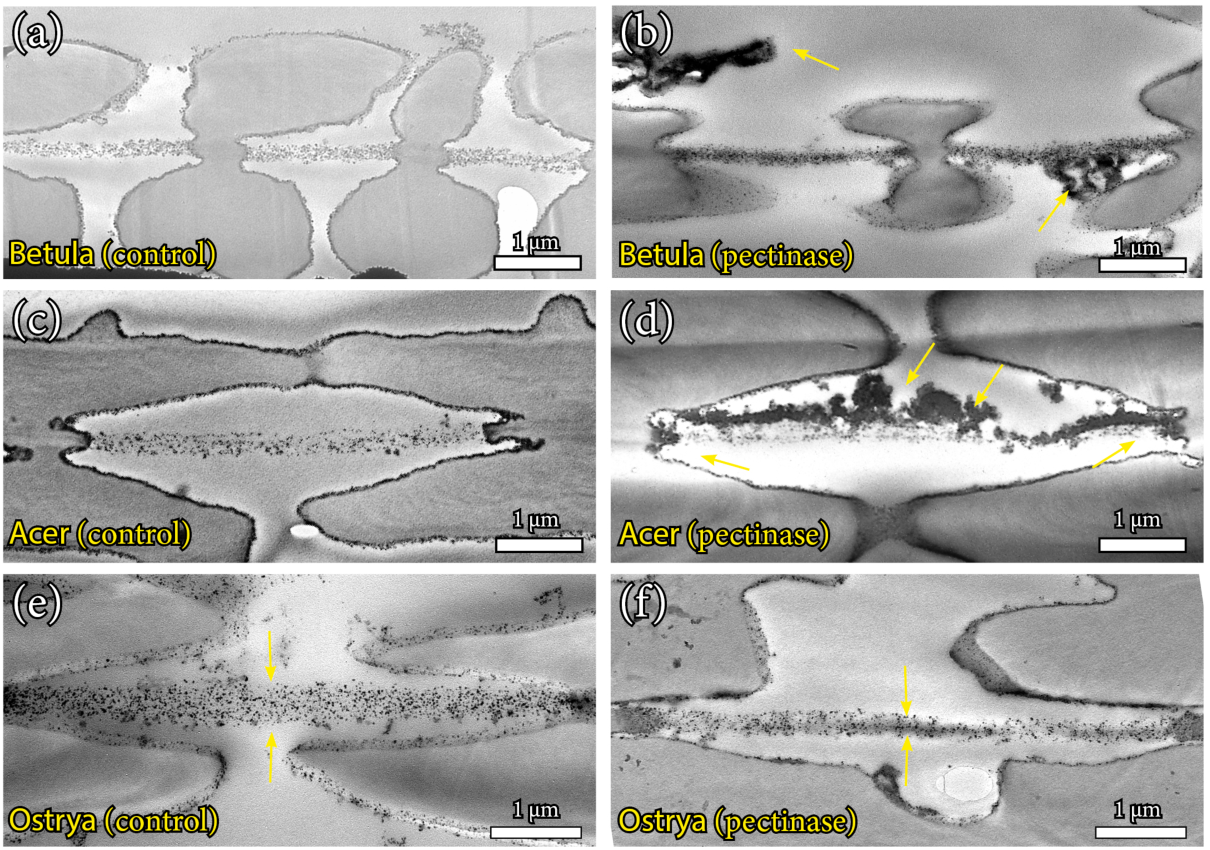
TEM images of *Betula nigra*, *Acer rubrum*, and *Ostrya virginiana* before (a,c,e) and after (b,d,f) pectin removal.

**Table 1.** Pit anatomical measurements of *Betula nigra*, *Acer rubrum*, and *Ostrya virginiana* before and after pectolyase treatment, obtained from transmission electron microscopy (TEM) images. Values are means with standard deviations. Sample sizes were *n* = 9 per treatment group for *B. nigra* and *A. rubrum* and *n* = 8 per treatment group for *O. virginiana*. *T_PM_*, pit membrane thickness; *D_PC_*, pit chamber depth; *D_PM_*, pit membrane diameter; *D_PM_*/*D_PC_*, dimension less diameter-to-depth ratio.

|  | ***B. nigra*** |  | ***A. rubrum*** |  | ***O. virginiana*** |  |
|  | *Control* | *Pectin Removal* | *Control* | *Pectin Removal* | *Control* | *Pectin Removal* |
|---|---|---|---|---|---|---|
| *T<sub>PM</sub>* (nm) | 218 ± 37 | 202 ± 34 | 240 ± 23 | 146 ± 35 | 471 ± 28 | 160 ± 22 |
| *D<sub>PC</sub>* (nm) | 489 ± 41 | 364 ± 53 | 668 ± 143 | 787 ± 67 | 611 ± 19 | 566 ± 26 |
| *D<sub>PM</sub>* (nm) | 1976 ± 163 | 2404 ± 220 | 4918 ± 262 | 5365 ± 320 | 5852 ± 243 | 4677 ± 314 |
| *D<sub>PM</sub>/D<sub>PC</sub>* | 4.1 ± 0.4 | 7 ± 1 | 7.4 ± 0.5 | 6.9 ± 0.6 | 9.6 ± 0.3 | 8.3 ± 0.8 |

Pit chamber depth, pit membrane diameter, and the diameter-to-depth ratio (aspect ratio) are reported in **Table 1**. The diameter-to-depth ratio was strongly correlated with P_50_ across the three species (Pearson correlation; *r* = −0.973, *R*² = 0.947, two-sided *P* = 0.148; *n* = 3 species). TEM images of pit membranes after pectin removal show the presence of substances with high electron density, typically on one side (**Fig. 4b,d,f**).

## Discussion

Resistance to embolism spread is shaped by a hierarchy of traits that includes the architecture of the vascular network, dimensions of individual vessels, and pit structure (Broderson et al. 2013; Wasson et al, 2021; Johnson et al, 2020; Lens et al., 2011; Avila et al., 2023; Loepfe et al., 2007; Bouda et al. 2022). Network connectivity and vessel grouping can isolate embolism or raise the tension required for their spread beyond air-seeding threshold of individual pit membranes (Watson et al., 2021; Mrad et al., 2021). Because embolism ultimately propagates from one conduit to another through bordered pits, these structures play a decisive role in embolism spread. To date, most attention has been focused on pit membrane thickness, which is known to correlate with P_50_ among species (Jansen et al., 2009; Lens et al., 2011; Tixier et al., 2014). Yet the physical basis of these correlations remains incompletely understood, and recent work suggests that local chemical and mechanical properties of the pit membrane itself may be equally or more decisive (He et al., 2026).

A comprehensive understanding of P_50_ is likely to benefit from considering pit membranes through a structural and compositional lens. The characteristic mesh size of primary cell wall cellulose networks is ∼10 nm in radius (Cosgrove 2014; Zhang et al 2016), which corresponds to a Laplace pressure about one order of magnitude more negative than typical P_50_ values of woody angiosperms (−1 to -3 MPa; Choat et al. 2012). Larger gaps between cellulose microfibrils seen in membranes dried for SEM are associated with less negative P_50_ values in *Acer* species (Lens et al. 2011), but the spacing observed is still too small to account for the measured P_50_. That pores in pit membranes large enough to satisfy the Laplace equation are not observed (e.g., Choat et al. 2004) has been described as a “pore-size paradox,” leading to the hypothesis that large pores may simply be rare (Wheeler et al., 2005). Several studies demonstrate that the chemical composition of pit membranes can affect embolism resistance (Herbette and Cochard 2010; Dusotoit-Coucaud et al. 2014; Fanton and Brodersen 2021). He et al. (2026) hypothesized that local dynamic interactions between cellulose and non-cellulosic components drive a dynamic process of pore formation that controls air-seeding. While that study looked at only a single species (*Acer rubrum*), comparison across a range of P_50_ values among species using comparable hydraulic measurements allows us to further understand the mechanism of embolism spread among species and gain insight into structural parameters associated with resistance to embolism.

### Pectin chemistry affect embolism spread among species

Our measured P_50_ values are consistent with published data for *Betula nigra* (Stiller & Sperry, 1999) and *Ostrya virginiana* (Rimer et al 2024). Together with *A. rubrum* measured with the same methods (−2.6 MPa; He et al. 2026), the three species span a 2 MPa range of P_50_ values from -1.7 MPa (*B. nigra*) to -3.7 MPa (*O. virginiana*). Pectin removal yielded P_50_ values approximately half of the control for all three species (**Fig. 5**). While *O. virginiana* has statistically more negative P_50_ after pectin removal compared to other species (p < 0.05), the proportional change (normalized by P_50_ of controls) show no statistical difference at a 99% confidence level (Supporting Information). Thus, although pectin removal did not collapse all three species to a common P_50_, the proportional change was conserved among the three species.

**Figure 5.**
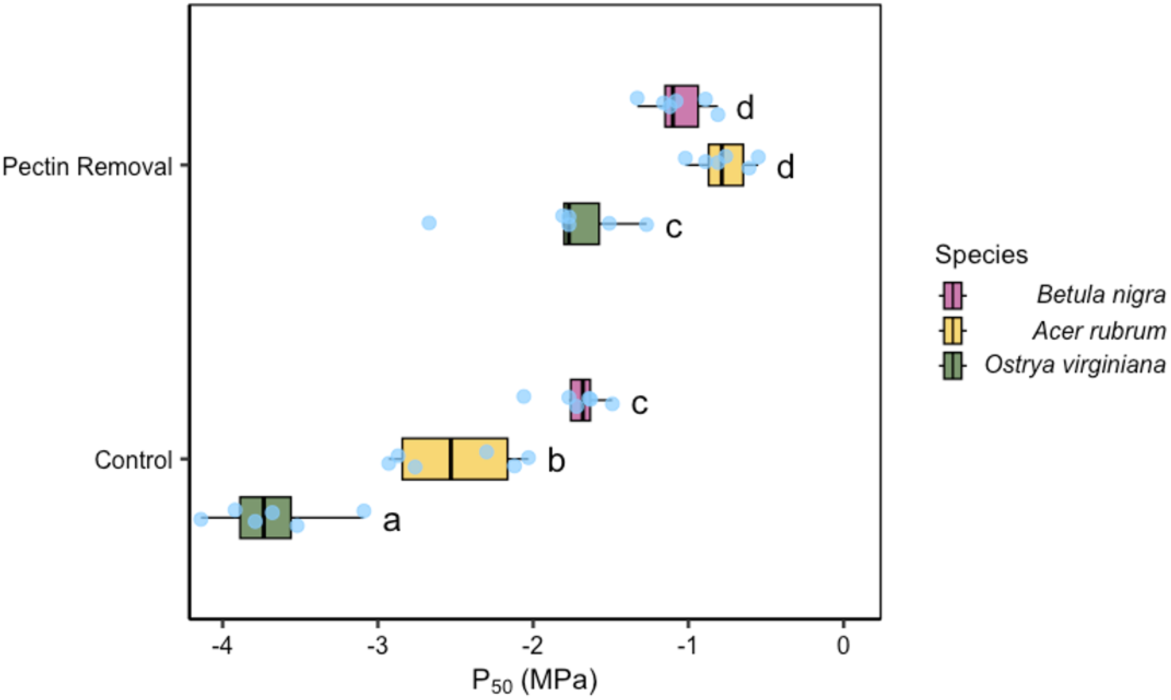
Effect of pectin removal on *Betula nigra*, *Acer rubrum* (replotted from He et al. 2026, with permission), and *Ostrya virginiana.* Bars represent means ± SE (n = 6 per treatment). Different lowercase letters indicate significant differences among groups based on Tukey-adjusted pairwise comparisons (α = 0.05).

Several studies also report large shifts in P_50_ after pectin digestion. In Dusotoit-Couchaud et al. (2014), enzymatic digestion of pectin in *F. sylvatica* and *P. tremula* resulted in P_50_ less negative than - 0.5 MPa, which corresponds to proportional changes larger than 50%. Six grape species were reported to have P_50_ ranging between - 0.92 and -1.48 MPa after pectin removal (Fanton and Brodersen 2021). Comparing these studies with the data presented here is complicated by the fact that Dusotoit-Couchad et al. use centrifugation without accounting for radial flow, while Fanton and Brodersen used single-vessel air injection which is potentially impacted by diffusive artifacts in species like grape that have long vessels. Nevertheless, these differences among P_50_ following pectin removal are consistent with the idea that other factors, such as the remaining non-pectin components of pit membranes, also contribute to resistance to embolism spread.

The significant shift in P_50_ of *O. virginiana* after calcium removal and the non-significant change in P_50_ of *B. nigra* (**Fig. 3**) suggest that pit membranes of *O. virginiana* may contain pectin with more exposed non-methylated regions. It is unknown whether pectin in *O. virginiana* has a higher total fraction of exposed calcium crosslinks, or if there is lignin present in the central region of pit membrane that could mask the crosslinked regions. The presence of pectin in the annulus of several species coincides with reports of lignin localization in the central region (Herbette et al., 2015; Plavcová and Hacke, 2011). This spatial pattern suggests that lignification may obscure calcium-mediated pectin crosslinking, or that a high degree of pectin methyl-esterification reduces the potential for crosslink formation (Plavcová and Hacke, 2011).

Removing calcium crosslinks from pit membranes affected P_50_ to varying degrees in 13 species of woody plants (Herbette and Cochard, 2010), with greater effects observed in species with more negative P_50_. In our previous study using *A. rubrum*, we showed that accounting for the radial flow during hydraulic measurements, which was not measured in the Herbette and Cochard study, corrects the P_50_ value such that calcium removal did not differ from the control (He et al. 2026). Because all vulnerability curves in this study have accounted for the radial flow, the change in P_50_ after calcium removal shows that there is significant amount of exposed demethylated pectin in the pit membranes of *O. virginiana*.

### Local molecular interactions of pectin polymers determine air-seeding threshold

Our experimental results demonstrate that without pectin, the pressure threshold for air penetration of the cellulose network for both species is dramatically lower than the control. Perfusing surfactant solutions in samples without pectin resulted in a smaller Laplace radius during embolism spread, yet the P_50_ value remained statistically unchanged (**Fig. 3**). The control stems exhibited the reversed pattern: adding surfactants did not impact the estimated Laplace radius but had a large effect on P_50_ values. This implies that the behavior of pit membranes transitioned from stiff in the control stems to soft after pectin removal. This shift aligns with results for *A. rubrum* (He et al. 2026), consistent with the idea that pectin removal has made the pit membranes locally compliant, allowing the cellulose microfibrils to be freed and slide to develop larger effective pathways.

The smaller shift in P_50_ due to calcium removal compared to pectin removal in *O. virginiana* indicates that pectin-calcium-pectin crosslinks, while capable of making a significant contribution, are less important than pectin-cellulose interactions for stabilizing cellulose microfibrils against movements that lead to air-seeding. Why then do *Acer rubrum* and *Betula nigra*, species that show large pectin removal effects on P_50_, not show a significant response of P_50_ to calcium removal as well? One possibility is that lignin is present in these more vulnerable species, which is consistent with the lack of shrinkage of pit membranes after pectin removal in *B. nigra*.

### Pit membrane thickness

Pit-membrane thickness correlates strongly with P_50_ across species (Lens et al. 2010; Jansen et al. 2009, 2012), yet this correlation can be reversed with seasons. For instance, seasonal shrinkage in grapevine was accompanied by increased resistance, with the shrinkage hypothesized to be due to the seasonal change in xylem sap composition (Sorek et al. 2021). These divergent trends raise a critical question: what are the factors that determine pit membrane thickness? Furthermore, in many TEM figures present in the literature, the density of pit membranes appears to vary among species, with thicker ones appearing to consist of less dense material and thinner ones appearing to consist of denser material (Tixier et al., 2014; Lens et al., 2013; Jansen et al., 2019).

The substantial shrinkage of pit membranes found in *O. virginiana* and *A. rubrum* after pectin removal (**Fig.4f**) may help in understanding the nature of pit membrane thickness. Thicker pit membranes could result from either more layers of cellulose or more swollen pectin with a high density of calcium crosslinks. In the case of these two species in our study, membrane thickness was reduced by removing pectin (**Fig. 4f**). In published TEM images, thick pit membranes appeared to be swollen in the middle, and thin in the areas that are directly “clamped” between the secondary wall (Jansen et al., 2009). TEM images show that the pit membrane of *Sorbus aria* is almost five times thicker than the adjacent primary walls between adjacent vessels, whereas in species such as *Populus tremula*, pit membrane and primary wall thicknesses appear similar (Jansen et al., 2009). The electron density of the adjacent primary cell walls is consistently greater than in the pit membranes, which might be an indication that thicker pit membranes may have the same fraction of materials (same layers of cellulose) as the adjacent cell walls. During xylem differentiation, it has been observed that maturation of pit membranes leads to slight swelling of the pit membrane (Schmid & Machado, 1968). It has also been observed that pit membranes become more electron-dense from the growing season to winter dormancy (Schmid & Machado, 1968; Wheeler, 1981). These observations suggest that the thickness of pit membranes can be altered without adding or removing cellulose from pit membranes (Schuetz et al, 2012; Evert, 2006).

The more negative P_50_ observed in *O. virginiana* relative to *A. rubrum* following pectin removal indicates that the cellulose network of *O. virginiana* can withstand greater applied load before failure. The thickness of pit membranes in *O. virginiana* without pectin (216 +/- 104 nm) did not differ significantly from that of *A. rubrum* (160 +/- 36 nm; Welch’s t-test, *t* = 1.050, df = 15.49, *P* = 0.310). It is possible that *O. virginiana* possess more cellulose microfibril layers or a higher cellulose microfibril density than *A. rubrum*, since these might be additional factors that affects the pathway for embolism to travel, which is a possibility mentioned in previous studies (Kaack et al. 2021; Pesacreta et al., 2005). The substantial shrinkage of pit membranes in *O. virginiana* (**Fig.4f**) have likely brought cellulose microfibrils close to one another, thereby decreasing the effective pore size via decreasing the pore volume fraction and increasing geodesic tortuosity (van Brakel and Heertjes 1974; Bhattad et al. 2011). Native (control) pit membrane may have a lower cellulose density, but the pectin plays the role of anchoring the cellulose microfibrils (He et al., 2026).

For species whose pits have a low diameter-to-depth ratio such as *B. nigra*, it is possible that the pit membranes have undergone significant global deformation at high degrees of tension, as several studies have shown TEM images that thin pit membranes can aspirate and deflect against the pit boarders. If deflection occurs, the degree of stretching depends on pit chamber depth and the aspect ratio between thickness and diameter (Tixier et al. 2014). Without local plastic deformation to allow large pores to emerge, the global strain due to the deflection of pit membranes is only around 10% (Capron et al 2014). The correlation between diameter-to-depth ratio and P_50_ across the three species therefore supports the hypothesis that local pore enlargement might be linked to global deformation. In addition, greater membrane thickness may also increase resistance to deflection through mechanical interactions among cellulose layers (Timoshenko & Woinowsky-Krieger, 1959; Tixier et al., 2014). However, *A. rubrum* and *B. nigra* differed in P_50_ despite having similar membrane thicknesses, suggesting that thickness alone cannot explain their differences in embolism resistance. Future studies could clarify how membrane thickness, microfibril organization, and pit geometry interact to influence deformation and pore enlargement.

Together, our findings suggest that pit membrane thickness should be interpreted in the context of membrane composition, microfibril organization, and pit geometry. Thickness may reflect both the amount of structural material and its degree of hydration, while pectin removal may alter microfibril packing and mobility without necessarily resulting in the same level of embolism resistance. Pit chamber geometry may further influence membrane deflection and the resulting changes in effective pore size. Thus, although thickness remains an informative parameter of embolism resistance, understanding differences among species and across seasons requires considering how chemical composition and structural organization interact with the mechanical constraints imposed by pit anatomy.

### Environmental considerations

*Betula nigra* is relatively vulnerable to embolism spread, yet it spans a broad geographic range from the southeastern United States to the upper Midwest and parts of New England (Little, 1971). Within this distribution, however, it is largely confined to habitats with consistently high soil moisture. In contrast, *Acer rubrum* is one of the most widespread tree species in North America, occupying environments from swamps to dry uplands (Hutnick & Yawney, 1961). *Ostrya virginiana* is similarly widespread, occurring across mesic to xeric habitats, although it is typically restricted to the understory and has denser wood than *A. rubrum* due to its slow growth (Metzger, 1990).

All three species are diffuse-porous and exhibit the same general pattern of spring-to-summer xylem production, even though *O. virginiana* grows more slowly in height than *A. rubrum* and *B. nigra*. Their broad ecological distributions indicate that embolism resistance alone does not constrain species ranges at continental scales, but instead more strongly influences performance at the level of local microsites. Pit membranes have been observed to shrink over the growing season in grapevines (Sorek et al., 2021), raising the possibility that pit-membrane properties are also modulated by microsite conditions during development. Faster cell expansion under high rainfall, for example, could produce thinner pit membranes which could require greater lignification to achieve high embolism resistance. By contrast, slow-growing species such as *O. virginiana* may retain more layers of cellulose, undergo less extensive pectin hydrolysis, and maintain higher levels of calcium-mediated cross-linking, thereby achieving embolism resistance with less reliance on lignin deposition. Additional factors, including cold hardiness, shade tolerance, and genetic plasticity, almost certainly interact with drought tolerance to allow these species to occupy wide geographic ranges (Delcourt & Delcourt, 1994). Future work that explicitly links growth rate to the microstructure and composition of pit membranes will help clarify these relationships.

Together, our results demonstrate that pectin chemistry plays a central role in modulating embolism resistance across both vulnerable and resistant species. A more mechanistic framework that incorporates pit-membrane thickness, ultrastructure, and chemical composition is nevertheless required to resolve the drivers of interspecific variation. Advancing this understanding will improve predictions of vegetation responses to climate change and inform efforts to enhance drought resilience in both natural and managed systems.

## Acknowledgements

The authors thank the Arnold Arboretum of Harvard University for providing access to *Ostrya virginiana* individuals in the living collection.

## Author contributions

NMH, FER, and ZH contributed to the design and conceptualization of the study. ZH performed most of the experiments with assistance from FER for some of the vulnerability curve measurements. JML and CFB performed TEM imaging and measurements. ZH wrote the manuscript; all authors contributed to the drafting and editing of the manuscript.

## Data availability

The data supporting the findings of this study are available in the Supporting Information accompanying this article.

