## Supplementary figures Fig. S1-2 for "Effect of pectin removal in two species with contrasting resistance to embolism spread"

### Supporting Information

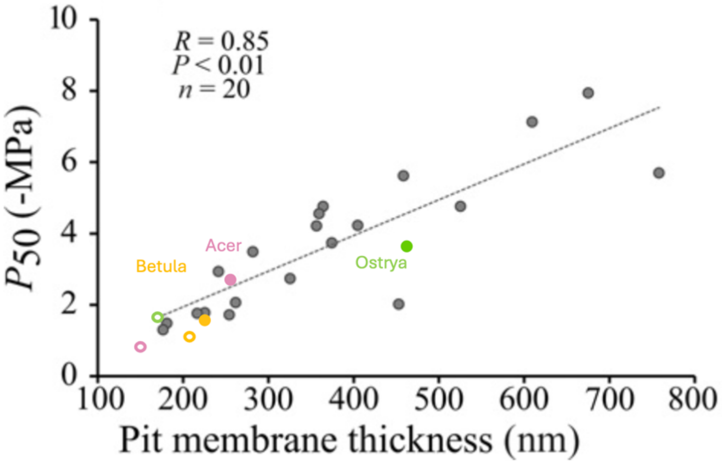


**Figure S1** Relationship between pit membrane thickness and embolism resistance ($P_{50}$). Grey circles and the dashed regression line are redrawn from Li *et al.* (2016) (fresh material; $R = 0.85$, $P < 0.01$, $n = 20$). Coloured circles show the mean pit membrane thickness and $P_{50}$ of the three species after pectin removal: *Betula nigra* (orange), *Acer rubrum* (pink), and *Ostrya virginiana* (green).

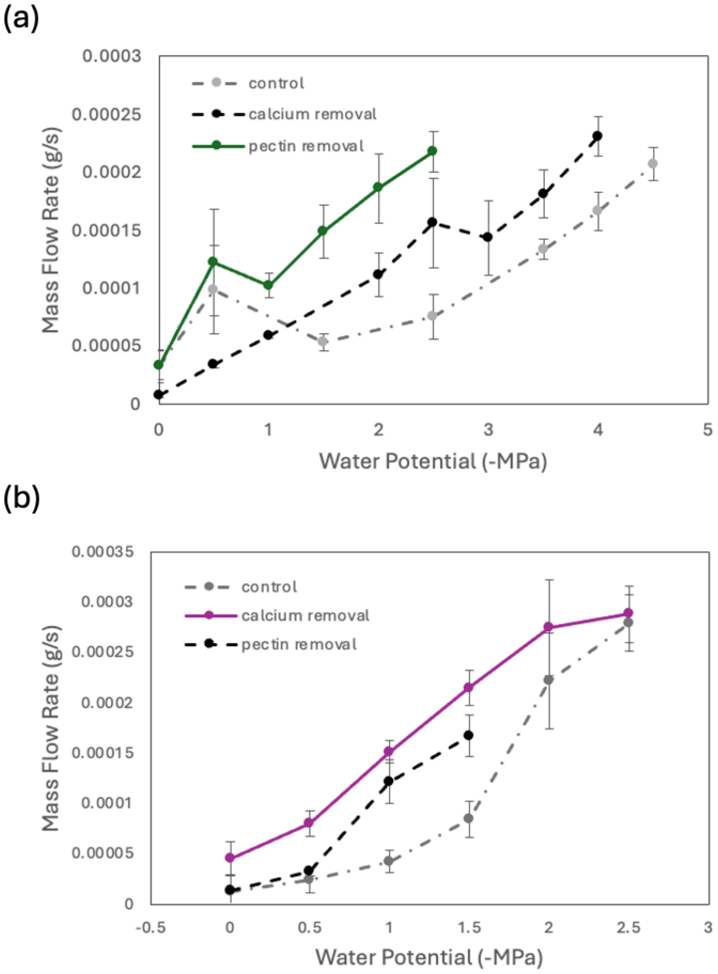


**Figure S2** The effect of calcium removal and pectin removal on radial flow in *O. virginiana* (**a**) and *B. nigra* (**b).**
