## Supplementary tables S1-S6 for "Effect of pectin removal in two species with contrasting resistance to embolism spread"

**Table S1** Results of one-way ANOVA for **Fig. 3a** and **Fig. 3b**. Treatment groups include control, control + surfactant, calcium removal, pectin removal, and pectin removal + surfactant

| Panel | Response | Df | *F* value | *P* value |
| --- | --- | --- | --- | --- |
| Fig. 2.3a | $P_{50}$ (MPa) | 4, 25 | 14.86 | < 0.001 |
| Fig. 2.3b | Radius (nm) | 4, 25 | 12.42 | < 0.001 |

**Table S2** Estimated marginal means (EMMs) for treatment groups in **Fig. 3a** and **Fig. 3b**. Values are shown as EMM ± SE with 95% confidence intervals. Lowercase letters indicate significant differences among groups based on Tukey-adjusted pairwise comparisons ($\alpha = 0.05$).

| Panel | Treatment | EMM | SE | Lower 95% CI | Upper 95% CI | Group |
| --- | --- | --- | --- | --- | --- | --- |
| Fig. 3a | Control | -1.718 | 0.105 | -2.01 | -1.425 | a |
| Fig. 3a | Calcium Removal | -1.617 | 0.105 | -1.91 | -1.324 | a |
| Fig. 3a | Control + Surfactant | -1.093 | 0.105 | -1.39 | -0.800 | b |
| Fig. 3a | Pectin Removal | -1.065 | 0.105 | -1.36 | -0.772 | b |
| Fig. 3a | Pectin Removal + Surfactant | -0.752 | 0.105 | -1.04 | -0.459 | b |
| Fig. 3b | Control + Surfactant | 60.5 | 8.08 | 38.1 | 83.0 | a |
| Fig. 3b | Control | 84.6 | 8.08 | 62.2 | 107.0 | ab |
| Fig. 3b | Pectin Removal + Surfactant | 90.6 | 8.08 | 68.2 | 113.0 | ab |
| Fig. 3b | Calcium Removal | 96.2 | 8.08 | 73.8 | 119.0 | b |
| Fig. 3b | Pectin Removal | 139.0 | 8.08 | 116.5 | 161.0 | c |

**Table S3** Results of two-way ANOVA and estimated marginal means (EMMs) for **Fig. 3c** and **Fig. 3d**. Factors include surfactant treatment and chemical treatment.

(A) ANOVA summary

| Panel | Response | Source | Df | $F$ value | $P$ value |
| --- | --- | --- | --- | --- | --- |
| Fig. 3d | Radius | Surfactant | 1 | 1.37 | 0.251 |
| Fig. 3d | Radius | Chemical | 2 | 10.45 | < 0.001 |
| Fig. 3d | Radius | Surfactant × Chemical | 2 | 5.87 | 0.007 |
| Fig. 3d | $P_{50}$ | Surfactant | 1 | 61.79 | < 0.001 |
| Fig. 3d | $P_{50}$ | Chemical | 2 | 14.20 | < 0.001 |
| Fig. 3d | $P_{50}$ | Surfactant × Chemical | 2 | 14.66 | < 0.001 |

(B) Estimated marginal means and groupings

| Panel | Surfactant | Chemical | EMM | SE | Lower 95% CI | Upper 95% CI | Group |
| --- | --- | --- | --- | --- | --- | --- | --- |
| Fig. 3c | No | Control | 39.4 | 7.05 | 19.4 | 59.3 | a |
| Fig. 3c | Yes | Pectin | 50.1 | 7.05 | 30.2 | 70.1 | a |
| Fig. 3c | Yes | Control | 53.6 | 7.05 | 33.6 | 73.5 | a |
| Fig. 3c | Yes | Calcium | 56.8 | 7.72 | 34.9 | 78.7 | ab |
| Fig. 3c | No | Calcium | 69.6 | 7.72 | 47.7 | 91.5 | ab |
| Fig. 3c | No | Pectin | 84.2 | 7.05 | 64.2 | 104.1 | b |
| Fig. 3d | No | Control | -3.69 | 0.184 | -4.21 | -3.17 | a |
| Fig. 3d | No | Calcium | -2.22 | 0.202 | -2.79 | -1.65 | b |
| Fig. 3d | No | Pectin | -1.80 | 0.184 | -2.32 | -1.28 | bc |
| Fig. 3d | Yes | Pectin | -1.39 | 0.184 | -1.91 | -0.87 | bc |
| Fig. 3d | Yes | Control | -1.35 | 0.184 | -1.87 | -0.83 | c |
| Fig. 3d | Yes | Calcium | -1.31 | 0.202 | -1.88 | -0.74 | c |

**Table S4** Results of two-way ANOVA testing the effects of species and chemical treatment on $P_{50}$.

| Source | Df | Sum Sq | Mean Sq | $F$ value | $P$ value |
| --- | --- | --- | --- | --- | --- |
| Species | 2 | 12.474 | 6.237 | 60.57 | < 0.001 |
| Chemical | 1 | 18.247 | 18.247 | 177.21 | < 0.001 |
| Species × Chemical | 2 | 2.711 | 1.356 | 13.16 | < 0.001 |
| Residuals | 30 | 3.089 | 0.103 | | |

**Table S5** Estimated marginal means (EMMs) of $P_{50}$ (MPa) for each species × chemical treatment combination obtained from the two-way ANOVA model.

| Species | Chemical | EMM (MPa) | SE | Lower 95% CI | Upper 95% CI |
|---|---|---|---|---|---|
| *Acer* | Control | -2.502 | 0.131 | -2.770 | -2.234 |
| *Betula* | Control | -1.718 | 0.131 | -1.990 | -1.451 |
| *Ostrya* | Control | -3.690 | 0.131 | -3.960 | -3.422 |
| *Acer* | Pectin Removal | -0.773 | 0.131 | -1.040 | -0.506 |
| *Betula* | Pectin Removal | -1.065 | 0.131 | -1.330 | -0.797 |
| *Ostrya* | Pectin Removal | -1.800 | 0.131 | -2.070 | -1.532 |

**Table S6** Tukey-adjusted pairwise comparisons among species × chemical treatment combinations based on estimated marginal means

| Contrast | Estimate | SE | df | t ratio | *P* value |
|---|---|---|---|---|---|
| *Acer* Control - *Betula* Control | -0.7833 | 0.185 | 30 | -4.228 | 0.0026 |
| *Acer* Control - *Ostrya* Control | 1.1883 | 0.185 | 30 | 6.414 | <0.001 |
| *Acer* Control - *Acer* Pectin Removal | -1.7283 | 0.185 | 30 | -9.329 | <0.001 |
| *Acer* Control - *Betula* Pectin Removal | -1.4367 | 0.185 | 30 | -7.755 | <0.001 |
| *Acer* Control - *Ostrya* Pectin Removal | -0.7017 | 0.185 | 30 | -3.787 | 0.0081 |
| *Betula* Control - *Ostrya* Control | 1.9717 | 0.185 | 30 | 10.642 | <0.001 |
| *Betula* Control - *Acer* Pectin Removal | -0.9450 | 0.185 | 30 | -5.101 | 0.0002 |
| *Betula* Control - *Betula* Pectin Removal | -0.6533 | 0.185 | 30 | -3.526 | 0.0157 |
| *Betula* Control - *Ostrya* Pectin Removal | 0.0817 | 0.185 | 30 | 0.441 | 0.9977 |
| *Ostrya* Control - *Acer* Pectin Removal | -2.9167 | 0.185 | 30 | -15.743 | <0.001 |
| *Ostrya* Control - *Betula* Pectin Removal | -2.6250 | 0.185 | 30 | -14.169 | <0.001 |
| *Ostrya* Control - *Ostrya* Pectin Removal | -1.8900 | 0.185 | 30 | -10.202 | <0.001 |
| *Acer* Pectin Removal - *Betula* Pectin Removal | 0.2917 | 0.185 | 30 | 1.574 | 0.6209 |
| *Acer* Pectin Removal - *Ostrya* Pectin Removal | 1.0267 | 0.185 | 30 | 5.542 | 0.0001 |
| *Betula* Pectin Removal - *Ostrya* Pectin Removal | 0.7350 | 0.185 | 30 | 3.967 | 0.0051 |

**Table S7** Estimated marginal means (EMMs) of proportional change in $P_{50}$ among species. Values are shown as EMM ± SE with 95% and 99% confidence intervals. Groupings are based on pairwise comparisons with adjusted p-values; different letters or numbers indicate significant differences at $\alpha = 0.05$ and $\alpha = 0.01$, respectively.

| Species | EMM | SE | 95% CI (lower - upper) | 99% CI (lower - upper) | Group ($\alpha = 0.05$) | Group ($\alpha = 0.01$) |
|---|---|---|---|---|---|---|
| *Betula* | 0.380 | 0.043 | 0.264 - 0.496 | 0.230 - 0.530 | a | 1 |
| *Ostrya* | 0.512 | 0.043 | 0.396 - 0.628 | 0.362 - 0.662 | a | 12 |
| *Acer* | 0.691 | 0.043 | 0.575 - 0.807 | 0.541 - 0.841 | b | 2 |
